# Antibodies against diphtheria toxin in human tetanus immunoglobulins products

**DOI:** 10.64898/2026.12.02.770712

**Authors:** Sylvain Brisse, Emma Bloch, Laura Hassall, Paul Stickings, Jesus F. Bermejo-Martin, Michael White, Julien Potet

**Affiliations:** Institut Pasteur, Université Paris Cité, Biodiversity and Epidemiology Bacterial Pathogens, Paris, France; National Reference Center for Corynebacteria of the diphtheriae complex, Institut Pasteur, Paris, France; European Reference Laboratory of Diphtheria and Pertussis, Institut Pasteur, Paris, France; Infectious Disease Epidemiology and Analytics Unit, Department of Global Health, Institut Pasteur, Université Paris-Cité, INSERM U1347, Paris, France; Medicines and Healthcare products Regulatory Agency (MHRA), South Mimms, Hertfordshire, EN6 3QG, UK; BioSepsis, Instituto de Investigación Biomédica de Salamanca (IBSAL), Gerencia Regional de Salud de Castilla y León, Paseo de San Vicente, 58-182, 37007 Salamanca, Spain; Centro de Investigación Biomédica en Red en Enfermedades Respiratorias (CIBERES), Instituto de Salud Carlos III, Avenida de Monforte de Lemos, 3-5, 28029 Madrid, Spain; Department of Medicine, Faculty of Medicine, Universidad de Salamanca, C. Alfonso X El Sabio, 37007, Salamanca, Spain; MSF-Access, 14-34 avenue Jean Jaurès, 75019 Paris, France

## Abstract

**Background:** Several human tetanus immunoglobulins (HTIG) products are prepared from sera of adults boosted with vaccines containing tetanus, but also diphtheria, toxoids. They might therefore contain high titers of immunoglobulins against diphtheria toxin (DT), of potential interest for therapeutic or prophylactic applications against diphtheria. We aimed to define the levels and protective function of anti-DT antibodies in HTIG products.

**Methods:** Three different commercial HTIG products were titrated for anti-DT antibodies using an Intelliflex system (Luminex). DT neutralization assays were performed on Vero cells.

**Results:** We show that HTIG products do contain anti-DT antibodies in quantities similar to anti-tetanus toxin antibodies. These are highly effective in neutralizing DT. However, matching the potency of equine diphtheria antitoxin products used in serotherapy would require between 400 and 1600 pre-filled syringes of 1 mL of HTIG for a single patient, probably precluding its use as therapy. In contrast, the concentration of anti-DT antibodies found in the three commercial HTIG products evaluated could be enough to achieve concentrations of these antibodies in plasma conferring full protection (0.1 IU/ml) against toxigenic diphtheria in children and at least partial protection (0.01 UI/ml) in adults.

**Conclusions:** This report opens a new avenue to clinically evaluate use of HTIG for prophylaxis against diphtheria in contacts of infected individuals as part of outbreak control measures.

## Introduction

Diphtheria is a vaccine-preventable and potentially fatal respiratory infection, which has been largely controlled globally following large-scale implementation of immunization [1]. However, in recent years decreasing vaccination is observed in multiple world regions [2], and the disease is still endemic in some countries, including India and Indonesia. Large outbreaks have occurred in recent years in Yemen, Bangladesh, Nigeria and other countries [3–6], and among vulnerable populations in Europe [7,8]. In addition, antimicrobial resistance is increasingly being reported, including against the two first line drug classes, beta-lactams and macrolides [9–12]. Adults in Europe and other high-income countries are offered vaccination boosters as part of their routine adult vaccination schedule, but rates of booster uptake remain low and seroprevalence studies in adults show insufficient anti-DT antibody levels for protection against diphtheria [13].

The severity of diphtheria is caused by the effects on human tissues of the diphtheria toxin (DT), an exotoxin secreted by toxigenic *Corynebacterium diphtheriae* strains during infection. After entering human cells, the toxin catalyzes ADP-ribosylation of elongation factor 2, causing protein synthesis arrest and cell death. Toxic damage can lead to cardiac, neurological and, more rarely, renal symptoms [14–16]. Death occurs in 5-39% of untreated and unvaccinated patients [16]. DT is one of the most potent exotoxins known, with a lethal dose in humans estimated at 50 ng/ kg of body weight.

While antimicrobial use for treatment and prophylaxis limits *C. diphtheriae* transmission, it does not prevent DT from causing tissue damage in infected patients. The main treatment against toxin-mediated manifestations of diphtheria is the administration of antiserum products containing high levels of anti-DT antibodies. First developed in the late 1890s, this serotherapy is still used today [17], and the only products in clinical use, known as equine diphtheria antitoxin or eDAT, remain antibody fragments purified from the serum of hyperimmunized horses. When administered early, this treatment significantly reduces the case fatality ratio [16]. Its adverse effects are a serious concern and include immediate hypersensitivity reactions and serum sickness [18]. Furthermore, eDAT suffers from batch-to-batch variation. A global shortage of eDAT supply was observed during recent large outbreaks, caused by a paucity of producers and limited production capacity [19,20].

As a potential alternative to horse antibody products, human antibodies induced either by infection in convalescent patients or by re-vaccination, can be used therapeutically for several infectious diseases [21]. The latter strategy is used against tetanus, with human tetanus immunoglobulin (HTIG) products prepared after boosting young adult volunteers with tetanus toxoid-containing vaccines. When injected in tetanus patients, these immunoglobulins can neutralize unbound toxin [22,23].

HTIG products were traditionally all derived from plasma of human volunteers immunized with tetanus toxoid alone. In the case of several HTIG products manufactured in high income countries, the vaccines used are combined tetanus-diphtheria vaccines, as vaccines containing tetanus toxoid alone are no longer available in the countries where volunteer plasma is collected. Therefore, they also contain antibodies to the diphtheria toxoid antigen, and it has been hypothesized that HTIG products may contain high levels of anti-DT immunoglobulins [24]. Here, we aimed to test this hypothesis and to estimate the potency of HTIG products against DT using binding and functional assays.

## Methods

### Products

The following HTIG products were procured by MSF: Tetanus gamma (batch number P13R2023, Kedrion Biopharma, Barga, Italy), HyperTET (batch number T03H033903 Grifols, S.A., Barcelona, Spain), and Gamma anti-Tetanus (batch number T04H063291, Grifols, S.A., Barcelona, Spain). HTIG is available in ampoules or prefilled syringes of 1 mL or 2 mL [25]. Its strength is 250 IU of human tetanus immunoglobulins per mL.

In this report, we refer to ‘eDAT’ (rather than just ‘DAT’, as is sometimes found in the literature) to designate medical products based on equine anti-DT antibodies intended for the treatment of diphtheria. We use the terms ‘anti-DT antibodies’ or ‘anti-DT’ to refer to the active ingredient in antibody-based products intended to neutralize DT. We use the term ‘Diphtheria Antitoxin’ or ‘DAT’ to refer to the standard reference used to measure the potency of different products in international units (IU).

### Luminex serological assay

To measure antibody levels against DT, a Luminex® fluorescent magnetic bead-based immunoassay was performed. A panel of three antigen-coupled beads was prepared, comprising DT, tetanus toxin (used as a positive control) and hepatitis C core antigen (used as a negative control). A 16-point, 2-fold serial dilution of HTIG products were prepared, starting at a dilution of 1/50 and ending at 1/1,638,400.

Briefly, in a 96-well plate, 50 µL of diluted HTIG product and 50 µL of antigen-coupled beads premix (500 beads/region/µL) were added. Both HTIG products and bead premix were prepared in PBT buffer (phosphate buffered saline containing 1% bovine serum albumin and 0.05% Tween-20). The plate was incubated on a shaker in the dark for 30 minutes at room temperature. Following incubation, the beads were washed three times using a magnetic plate separator and PBT buffer. For the detection of antigen-specific IgG, a secondary antibody conjugated to R-phycoerythrin (from Jackson Immunoresearch, UK; cat#709-116-098) was utilized at a 1/120 dilution; 50 µL of the secondary antibody were added to each well and incubated on a shaker in the dark for 15 minutes at room temperature. Following incubation, the beads were washed as described above. Finally, 100 µL of PBT buffer was added to the final volume. Plates were read using the Intelliflex system at low Photomultiplier Tube (PMT) settings and the median fluorescence intensity (MFI) was measured.

### VERO cell neutralization assay

The anti-DT antibodies in HTIG products were tested for their ability to neutralize DT using the Vero cell toxin neutralization test (TNT). The Vero cell method is based on the assay first described by Miyamura and co-workers [26], with modifications to include spectrophotometric determination of assay endpoints [27].

The Vero cell assay was performed using a DT dose referred to as Lcd/100 (Lcd stands for limit of cytopathic dose). This is defined as the minimum concentration of DT required to produce a cytopathic effect in Vero cells when DT is mixed with a fixed concentration of a reference antitoxin at 0.01 IU/mL. The 1st International Standard for Diphtheria Antitoxin Human (10/262, 2 IU/ampoule) was used to pre-determine the toxin dose and was also included in the TNT as the reference antitoxin for determination of sample neutralizing antibody titers in IU/mL.

Complete culture medium was prepared using minimum essential medium (MEM) supplemented with 5% fetal bovine serum, 1x antibiotic-antimycotic solution, 2mM L-Glutamine, 0.1% D-Glucose and 0.015M HEPES. Pre-diluted samples and the reference antitoxin (100 µl/well) were added to the first row of a 96-well tissue culture plate (Falcon). Serial two-fold dilutions (50 µl) were prepared down the plate in complete medium. Purified DT (NIBSC 02/154) was diluted to 0.01 Lf/mL (Lf: limit of flocculation) in complete medium and added to all sample and reference wells (50 µl). The plates were incubated at 37°C for 1 hour for toxin neutralization to occur. At the end of the incubation period, 50 μl of a Vero cell suspension (in complete culture medium) containing 4×10E5 cells/mL was added to all sample wells. Control wells containing cells only (cell control) or cells in complete medium containing DT (toxin control) were also included. Plates were incubated at 37°C for 6 days. After 6 days, cell viability was assessed using a tetrazolium dye (MTT). Here, 10 µl of MTT (5 mg/mL) was added per well and plates were incubated at 37°C for a further 4 hours. Supernatants were then removed and the MTT-formazan product in viable cells was extracted using 10% w/v sodium dodecyl sulphate in 50% v/v dimethylformamide, pH 4.7 (100 µl/well). Plates were returned to the incubator overnight to allow for complete extraction and solubilization of the colored product, and the OD was read at 570 nm. The neutralizing antibody titer of each sample was determined by comparing the last well of the reference antitoxin preparation showing neutralization of the toxin (defined as OD > 50% of the ‘cell only’ control wells) with the last well of the test serum preparation demonstrating the same effect.

## Results

### Detection of anti-DT antibodies by Luminex assay

A multiplex serological assay was used to measure antibodies to tetanus toxin, hepatitis C core antigen, and DT in two pre-filled syringes of each of the three HTIG products investigated **(Figure 1**). For IgG antibodies to tetanus toxin, a high-dose hook effect was observed, with a log-linear reduction in MFI observed only after a 1/12,800 dilution. A high-dose hook effect was not observed for IgG antibodies to hepatitis C core antigen. Due to the highly concentrated nature of the HTIG products, some background reactivity to hepatitis C core antigen was observed, but this disappeared at higher dilutions. IgG antibodies to DT followed a similar pattern to tetanus toxin, with a high-dose hook effect observed, and a log-linear reduction in MFI observed after the 1/12,800 dilution.

**Figure 1.**
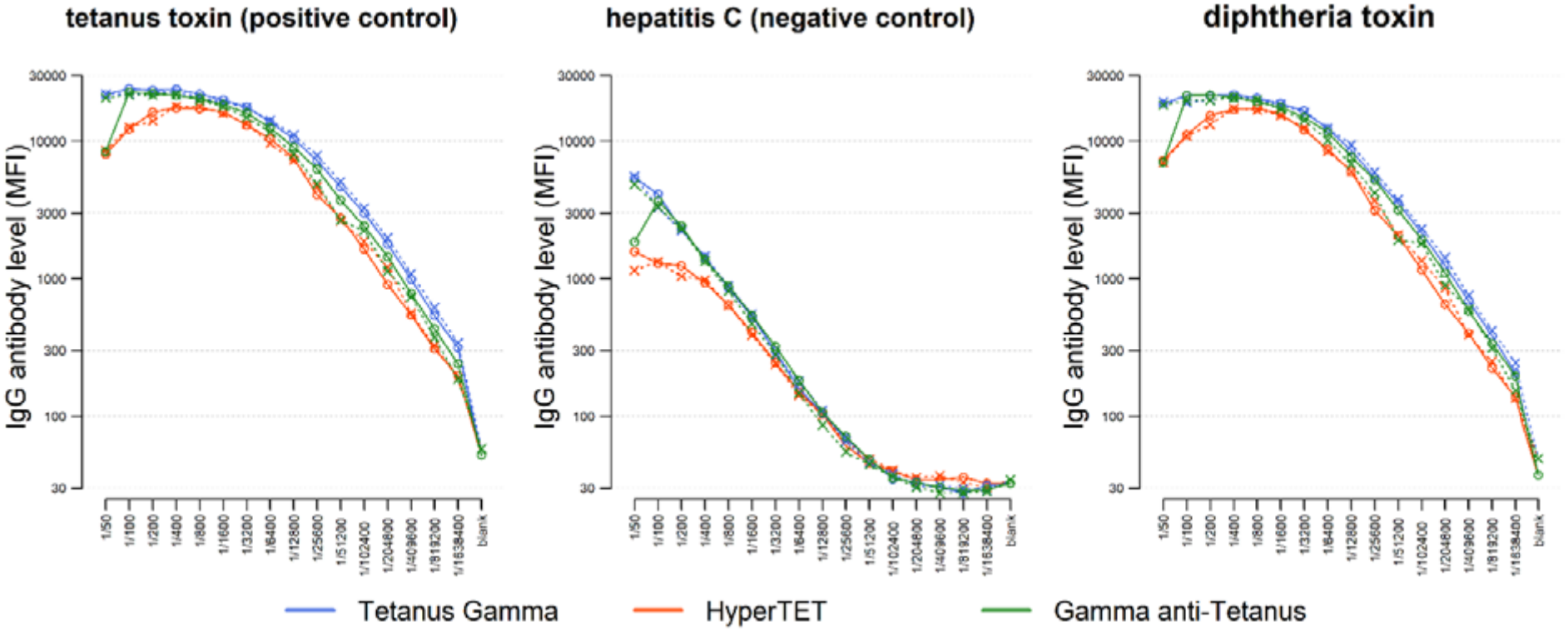
Antibody levels in HTIG products. IgG antibody levels measured in median fluorescent intensity (MFI) to tetanus toxin, hepatitis C core antigen, and diphtheria toxin. For each of the three HTIG products, two separate pre-filled syringes were tested, indicated by a circle and a cross.

### Detection of neutralizing antibodies by Vero cell assay

The DT-neutralizing activity of the three HTIG products is shown in **Figure 2**. The potency, expressed in IU relative to the WHO international standard for Diphtheria Antitoxin, was 64.0 IU/mL (Kedrion Tetanus Gamma and Grifols HyperTET) or 45.3 IU/mL (Grifols Gamma Anti-Tetanus). It was approximately 20 times higher than the potency of the WHO international standard for Diphtheria Antitoxin.

**Figure 2.**
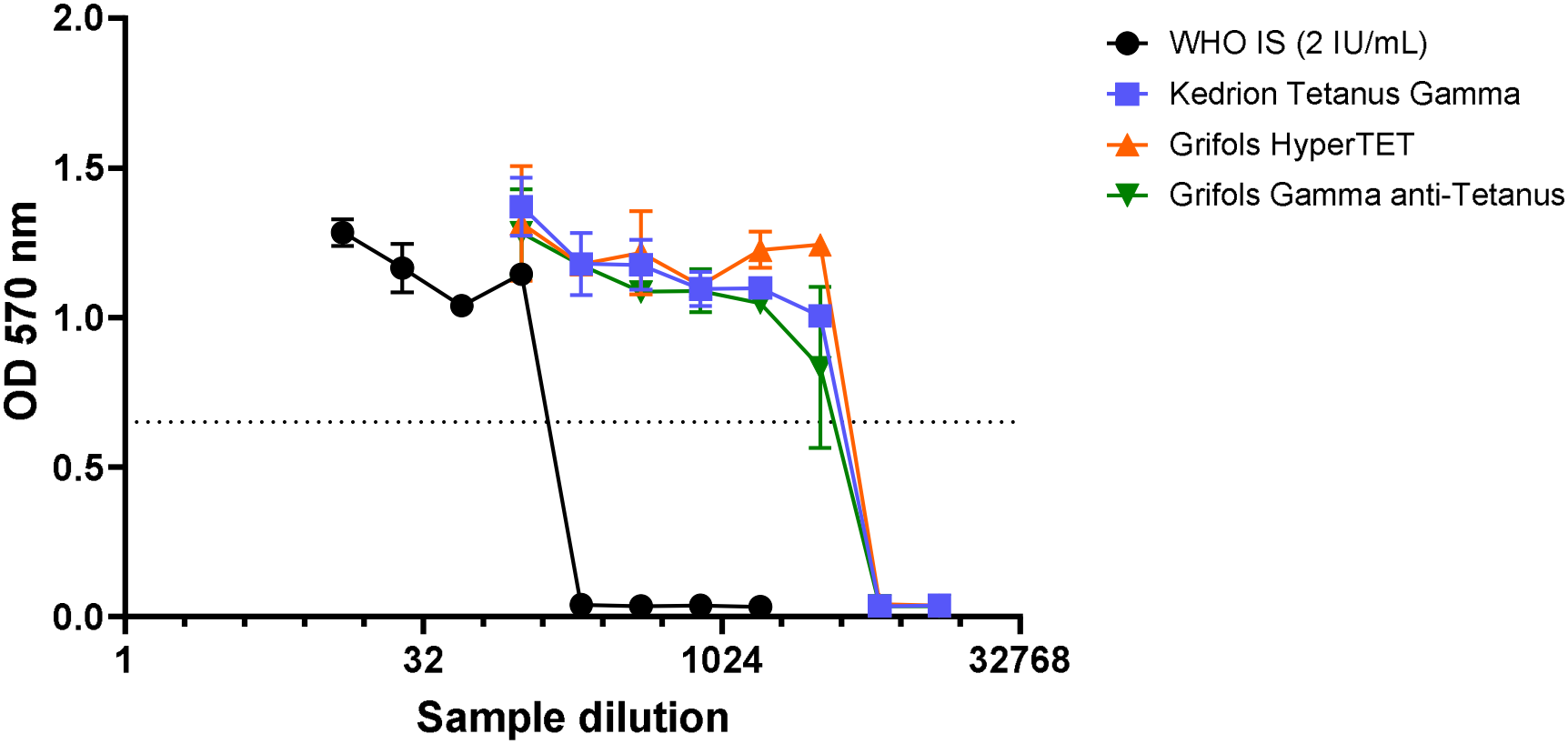
Diphtheria-toxin neutralizing activity of three HTIG products. Data are the mean ± SD from a single experiment with duplicate columns. The horizontal dotted line represents the 50% cytotoxicity cut-off that is used to calculate the relative potency estimates for the samples. IS: international standard. WHO IS: World Health Organization international standard.

## Discussion

Recent large outbreaks of diphtheria have reminded us of the resurging burden and high case fatality rate of this infection [5,7]. Unfortunately, the clinical management of diphtheria infections and the containment of large outbreaks are threatened by several factors, including decreasing vaccination coverage in many settings, the emergence of antimicrobial resistance, and the paucity of eDAT stockpiles leading to difficulties of eDAT procurement during large outbreaks. For example, Médecins Sans Frontières (MSF) supported several hospitals in Kano, Nigeria, with the management of diphtheria cases in 2023 and 2024. Between January 2023 and March 2024, less than one-third of patients hospitalized for diphtheria in facilities supported by MSF received eDAT (2417 out 8011, 30.2%). In addition, patients who received eDAT did not always get an optimal dose [28].

Monoclonal antibodies present multiple advantages and have proven useful therapeutic or prophylactic agents for other infectious diseases. They represent a promising route to develop novel anti-DT products. The S315 monoclonal antibody (Mass Biologics, University of Massachusetts Medical School) has completed preclinical studies [29] and a phase 1 trial [30] that suggested high potency and safety but has not progressed into phase 2. Independently, a German-led collaboration has identified two promising monoclonal antibodies, but these were only tested in pre-clinical trials so far [31]. One anticipated difficulty of implementing therapies with monoclonals is their high development cost, which might be a barrier to their use for diseases that mostly happen in resource-limited settings, such as diphtheria.

Human polyclonal antibodies represent another interesting alternative avenue with many advantages over equine polyclonal antibodies, including a much better safety profile. HTIG products are thus preferred to equine tetanus immunoglobulins for both prophylaxis and treatment of tetanus [32]. These products are prepared from human plasma donations from individuals who recently received a tetanus vaccine booster. In many cases, the vaccine used will also contain the diphtheria toxoid and can therefore be expected to increase anti-DT antibody responses in addition to anti-tetanus toxin responses. This opportunity prompted us to test this possibility.

Our results show that the level of anti-DT antibodies in HTIG products is at similar level as those of anti-tetanus toxin antibodies. We detected similar amounts of anti-DT antibodies in the three products tested. We also show that the HTIG products have a potent neutralization effect against DT in the Vero cell assay (range 45 – 64 IU/mL). The potency is around five times higher than that measured previously in intravenous immunoglobulin (IVIG) products [33]. This can be explained by the fact that HTIG products are derived from the plasma of individuals who have recently received a diphtheria-toxoid containing vaccine, whereas IVIG is prepared from normal human immunoglobulin.

For diphtheria treatment, WHO recommends eDAT dosage of between 20,000 IU and 80,000 IU [34], even though these recommendations are largely empiric. Based on our results, the amount of anti-DT in HTIG products is approximately 50 IU/mL. Therefore, a treatment of an active diphtheria infection would require between 400 and 1600 HTIG syringes or ampoules of 1 mL to reach an antibody amount equivalent to 20,000 IU and 80,000 IU of eDAT. Clearly, treating a diphtheria patient with this volume of product would not be feasible. The dosage of eDAT for diphtheria differs from the dosage of HTIG for tetanus, whereby the same low dose of 500 IU is recommended for prophylaxis and treatment making the HTIG products a practical solution for tetanus. Affinity chromatography might be used to concentrate anti-DT immunoglobulins, but this approach would add to the cost of the final product. In any case, the gap to reach 80,000 IU seems so big that it is yet unclear whether it would be a viable solution.

It might nonetheless be interesting to consider an alternative usage: could HTIG products be suitable for prophylaxis of diphtheria in unvaccinated individuals as part of outbreak control measures? Unvaccinated individuals who are close contacts of a diphtheria patient usually receive antimicrobial prophylaxis, but not prophylactic antibodies. Sero-epidemiological studies have defined the protective DAT concentration: a concentration of 0.01 IU per mL of serum or plasma is believed to confer minimal protection against diphtheria, while plasma/serum concentrations of ≥0.1 IU/mL are generally considered to confer full protection against the disease [35,36].

eDAT products are not suitable for post-exposure prophylaxis due to their intravenous administration route, limited supply and poor safety profiles. However, if a relatively low volume of HTIG product were able to induce protection quickly against diphtheria after intramuscular administration, a passive immunisation strategy could be considered for post-exposure prophylaxis of unvaccinated contacts of an index diphtheria case.

Young children, as they have a much lower volume of serum than adults, are expected to reach the protective DAT serum concentration with the administration of a much lower volume of HTIG compared to adults. Although there are no works specifically evaluating this aspect, we considered different approaches to estimate the volume of HTIG product that would be needed to reach the protective concentrations of DAT in serum or plasma.

### Total blood volume model

The blood volume of an adult weighing 70 kg is around 5 litres. This corresponds to approximately 2,750 mL of serum (5 L * 55%). Assuming that the entire dose of anti-DT antibodies is evenly distributed in the bloodstream following intramuscular administration, a dose of 275 IU of DAT would be needed to achieve a DAT serum concentration of 0.1 IU/mL. According to our finding that each mL of HTIG contains 45 IU or 64 IU of DAT, a dose of 275 IU of DAT corresponds to between 4.3 mL and 6.1 mL of HTIG. Under this very basic model, between 4.3 mL and 6.1mL would be enough to confer full protection against diphtheria to an adult weighing 70 kg.

### Model based on tetanus antibodies pharmacokinetics

Forrat *et al*. [37] evidenced that, 24 hours following intramuscular administration of 500 IU of HTIG (in 2 mL), 83% of adult subjects had reached the minimum seroprotective level against tetanus toxin (0.01 IU/mL), and almost 80% reached 0.1 IU/mL after 72 hours. Considering the DAT concentrations found in the vials of HTIG tested in our study (45 IU/mL or 64 IU/mL), it would be necessary to administer between 7.8 mL and 11.1 mL of HTIG to give the equivalent of 500 IU of DAT. Assuming that human antibodies administered in 2 mL and 7.8-11.1mL have similar bioavailability and absorption kinetics, a dose of between 7.8mL and 11.1 mL of HTIG would confer full protection against diphtheria in most adults 3 days after administration (plasma/serum DAT concentration ≥ 0.1 IU/mL). However, all the individuals participating in the Forrat *et al*. study had received primary immunization against tetanus at least 10 years before the study, and in consequence some of them had already protective levels of anti-tetanus toxin antibodies before HTIG administration, which represented an important confounding factor.

### Model based on human rabies immunoglobulins

another pharmacokinetic model was published by Hanna *et al* [38] with HyperRab®, a human rabies immunoglobulin (HRIG) product manufactured via the same process as HTIG. Since the normal population lacks basal anti-rabies antibodies, the results of this model are useful to estimate the potential concentrations of anti-DT antibodies in plasma following HTIG administration in individuals not previously vaccinated against diphtheria. The authors demonstrate that the intramuscular administration of 20 IU/kg to healthy volunteers translates into a concentration of 0.11 IU/mL of HRIG in plasma 24 hours later [38]. We then assume that a dose of 2 IU/kg would translate into a HRIG plasma concentration of 0.011 IU/mL.

Let’s take the example of a child weighing 15 kg. In this case, 20 IU/kg of HyperRab® corresponds to 300 IU, or just 1 mL. According to our findings, between 4.7 mL and 6.7 mL of HTIG contain 300 IU of DAT. If we assume again that human antibodies administered in 1 mL of HRIG and 4.7-6.7 mL of HTIG have similar bioavailability and absorption kinetics, a dose of between 4.7 mL and 6.7 mL in a child weighing 15 kg would be enough to reach 0.11 IU/mL of DAT in plasma 24 hours later, a value above the protective DAT plasma concentration full protection threshold [36].

Figure 3 estimates the volumes of HTIG to be administered intramuscularly in individuals of different ages and weights to induce a DAT plasma concentration of either 0.011 IU/mL or 0.11 IU/mL 24 hours later, considering the DAT concentrations we measured in HTIG. The results support that volumes of HTIG ranging between 0.1 and 3 mL could provide at least partial protection against diphtheria to both children and adults up to 70 kg. The figure also shows that volumes of HTIG ranging between 1 and 6 mL could provide full protection against diphtheria in children up to 15 kg. These estimates are particularly relevant since children are among those developing the most severe forms of diphtheria.

Overall, the above models support the use of HTIG to confer at least some degree of protection against diphtheria to unvaccinated children and adults. During an outbreak of diphtheria, post exposure prophylaxis of unvaccinated contacts of an index case, particularly within the same household, could therefore include not only antibiotics and diphtheria toxoid vaccination, but also the intramuscular administration of HTIG. The volumes of HTIG calculated by these models would need to be administered in separate intramuscular injections. While HTIG might confer immediate passive immunity, vaccination is expected to confer more durable active immunity. Based on the plasma half-life of other antitoxins administered intramuscularly, HTIG could protect individuals up to three weeks, enough time until the post-vaccination immune response has been mounted. HTIG could be especially interesting for the prophylaxis of diphtheria in the individuals with immunosuppression (*i*.*e*., due to HIV infection or malnutrition).

**Figure 3.**
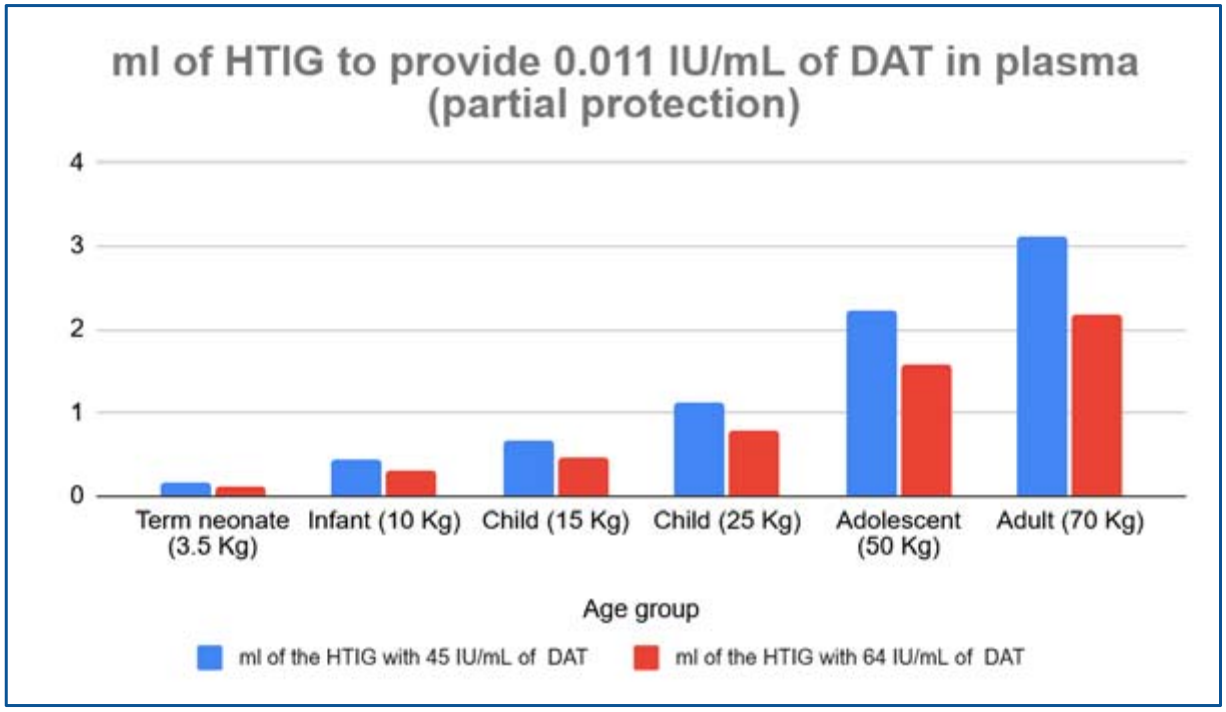
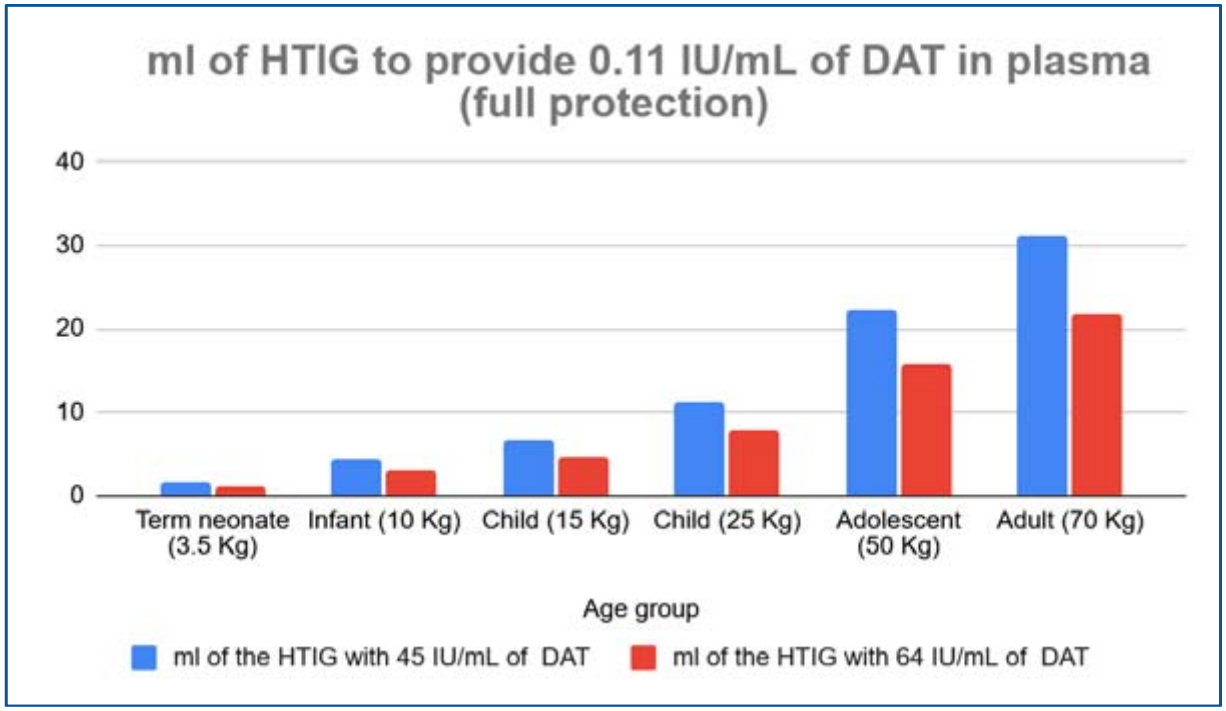
Estimation of the HTIG volumes necessary to confer plasma levels above partial (upper panel) or full (lower panel) protective levels of DAT against diphtheria in unvaccinated individuals. These estimations are based on a previous pharmacokinetic model of anti-rabies immunoglobulin (see text).

Clearly, the risk/benefits balance of a prophylactic strategy should be the object of proper clinical studies. Besides, if this prophylactic strategy were to be followed, potential interference of HTIG administration with the diphtheria toxoid contained in the vaccine should be considered, as there is a risk that it might reduce the immunogenicity of the diphtheria vaccine. Of note, the co-administration of HTIG and the tetanus vaccine is safely used for the prevention of tetanus in individuals with high-risk wounds who are not adequately immunized, with the precaution of administering HTIG and the tetanus vaccine in different limbs [39].

## Conclusions

The world is facing a global shortage of eDAT, the only authorized symptomatic treatment of toxin-mediated signs of diphtheria. In face of this therapeutic impasse against a reemerging disease, this study explored one potential avenue for novel anti-DT treatment. We show that the levels of diphtheria toxin-neutralizing antibodies in 3 HTIG products, which are already authorized in human subjects for the indication of tetanus, exceed levels typically found in IVIG products. While these levels are not sufficient for use of HTIG for diphtheria therapy (based on the current dosage recommendations for eDAT), they may be sufficient for effective prophylaxis against diphtheria as part of outbreak responses, and we suggest that this should be an active area of future clinical research.

## Author contributions

Initial idea: JFBM; Conceptualization of the study: JFBM, JP, SB, MW; Experimental work: EB, LH; Validation of data: PS, MW; Funding of experiments: MW, PS, JP; Project Supervision: SB, JP; Writing original draft: SB, JFBM, MW, PS; Writing, review and editing: all authors.

## Acknowledgements

We thank Solène Cottis (Institut Pasteur) for organizational help at the inception of this project, as well as Ana de la Peña et Rachid Wiazzane (MSF) for their assistance with procuring HTIG.

## Conflicts of interest

The authors declare that there are no conflicts of interest. HTIG products were purchased from the providers, who had no influence on the decision to publish, nor on the contents of the manuscript.

## Funding

This research was supported by institutional funding.

## Open access statement

This research was funded, in whole or in part, by Institut Pasteur. For the purpose of open access, the authors have applied a CC-BY public copyright license to any Author Manuscript version arising from this submission.

## Notes

### Competing Interest Statement

The authors have declared no competing interest.

